# Intramembranous osteoblast maturation involves NEDD4-dependent regulation of Wnt signalling

**DOI:** 10.64898/2026.12.07.772024

**Authors:** Iman Lohraseb, Ceilidh Marchant, Peter McCarthy, Sharad Kumar, Hiroshi Kawabe, Sophie Wiszniak, Quenten Schwarz

## Abstract

Intramembranous ossification is essential for craniofacial development and requires tightly regulated signalling to coordinate osteoblast differentiation and progenitor maintenance. The E3 ubiquitin ligase NEDD4 is required for normal craniofacial bone formation, although the molecular mechanisms underlying this requirement remain poorly understood. Here, we identify Dishevelled 2 (DVL2) and DVL3 as substrates of NEDD4 in neural crest cells. NEDD4-mediated ubiquitination of DVL2 and DVL3 constrains downstream Wnt signalling activity. Loss of NEDD4 increases canonical Wnt signalling, resulting in elevated β-catenin, and enhances Rho activation, consistent with altered non-canonical Wnt signalling. *In vitro*, NEDD4 deficiency promotes osteogenic differentiation in mesoderm-like cell models, whereas neural crest-specific deletion of Nedd4 disrupts osteoblast development *in vivo*. In the developing craniofacial skeleton, loss of NEDD4 is associated with increased Wnt signalling, altered osteoblast precursor organisation and reduced maintenance of proliferating osteoblast progenitors. Together, these findings identify NEDD4-mediated regulation of DVL as an important mechanism constraining Wnt signalling during neural crest-derived osteoblast development and intramembranous ossification.

## Introduction

Craniofacial development is a complex morphogenic process that relies on highly orchestrated interactions between multiple cells of different origin. A major contributor to the cranial skeleton are neural crest cells, transient embryonic stem cells originating from the neural tube that migrate extensively into distal tissues to give rise to a variety of mature cell types (Otto et al., 1997). Cranial neural crest cells that migrate into the facial primordia differentiate into bone and cartilage of the facial skeleton, connective tissue, smooth muscle and glial cells of the facial ganglia (Nakashima, et al. 2002). Highly prevalent craniofacial birth defects such as Treacher Collins syndrome, Pierre Robin sequence, craniosynostosis and cleft lip / palate are commonly thought to arise from defects in specification, migration, differentiation and/or survival of cranial neural crest cells (St-Jacques et al. 1999).

In addition to neural crest cells contributing to anterior cranial bones (i.e. mandible, maxilla and frontal bones) and calvaria, bones located in the posterior of the head, such as the parietal and occipital bones, derive from mesoderm. Differences in origin also extend to the process of bone formation, with anterior and parietal bones arising through intramembranous ossification, while all other bones in the skull arise through endochondral ossification. During the process of intramembranous ossification mesenchymal progenitor cells condense and differentiate directly into osteoblast progenitors which progress through a series of differentiation steps to form mature osteoblasts and osteocytes that deposit and mineralize bone matrix. In contrast, endochondral ossification proceeds with mesenchymal condensations first giving rise to chondrocytes that form a cartilage precursor which is subsequently replaced by osteoblasts and osteocytes.

In both intramembranous and endochondral ossification the commitment of mesenchymal cells into bipotent progenitors of chondrocytes and osteoblasts is marked by expression of SRY-box transcription factor 9 (Sox9) and Runt-related transcription factor 2 (RunX2) (Komori et al., 1997, Otto et al., 1997). Differentiation of these progenitors along the osteoblast lineage is initiated by Osterix 1 (Osx1) which drives expression of mature osteoblast markers such as Collagen 1a1 (Col1a1) and Bone Sialoprotein (BSP) (Nakashima et al., 2002). Another distinction between the two bone formation processes are the molecular mechanisms regulating the transcription programs that control the differentiation steps. Whereas Indian hedgehog (Ihh) has critical roles in endochondral ossification it is dispensable for intramembranous ossification (St-Jacques et al., 1999). Moreover, while Wnt signalling is essential for both differentiation processes, it has contrasting roles in regulating osteoblast differentiation during endochondral and intramembranous ossification (Xu et al., 2018a).

The Wnt family consists of 19 secreted glycoproteins that represent an evolutionary conserved mechanism of intercellular signalling (Lojk and Marc, 2021). Upon binding to cell surface receptors from the Frizzled (Fz) and low-density lipid receptor protein 5/6 (LRP5/6) families Wnts lead to activation of Dishevelled (DVL1-3) proteins that are principal components of the signalling pathway. DVL proteins are thought to act as a branch point in controlling the progression of Wnt signals along canonical or non-canonical pathways, but in some situations can activate both pathways in unison (Almeida et al., 2005, Nalesso et al., 2011, Qiu et al., 2011). Within the canonical pathway activation of DVL is thought to promote binding of Axin and GSK3B to inhibit degradation of β-catenin. Stabilisation of β-catenin promotes its relocation to the nucleus where it serves as a coactivator of TCF/LEF transcription factors to activate Wnt responsive genes. Within the non-canonical pathway DVL is thought to interact with alternative partners to promote activation of the small GTPases Rho and Rac which govern cell polarity and cytoskeletal rearrangements. How DVL transmits and specifies the direction of complex signals remains largely unknown. Site-specific phosphorylation has been found to regulate the strength and type of signalling pathway that is transmitted (Sharma et al., 2018). Ubiquitination has also been suggested to regulate DVL activity. Thus, multiple E3 ligases, including KLHL12-cullin3, ITCH, NEDDL4, pHVL and NEDD4 have been found to target DVL proteins for degradation to regulate their function (Angers et al., 2006, Ding et al., 2013b, Gao and Chen, 2010, Nethe et al., 2012, Novellasdemunt et al., 2020). In addition, the de-ubiquitinases CYLD and USP4 have been proposed to remove ubiquitin from DVL to negatively regulate β-catenin activity during tumour growth and bone formation (Tauriello et al., 2010, Zhou et al., 2016).

Canonical Wnt signalling has essential roles in many stages during the development of neural crest and bone. β-catenin promotes commitment of mesenchymal cells to the osteoblast lineage while simultaneously inhibiting chondrocyte differentiation and adipogenesis (Bennett et al., 2005, Kang et al., 2007). Following commitment to the osteoblast lineage, β-catenin promotes differentiation during endochondral ossification, but inhibits osteoblast maturation during intramembranous ossification (Xu et al., 2018a). Thus, while stabilization or upregulation of β-catenin in Osx-positive cells leads to premature osteoblast differentiation in endochondral bone, it also leads to a block in osteoblast maturation in intramembranous bone. Non-canonical Wnt signalling also promotes commitment to the osteoblast lineage (Qiu et al., 2011) and regulates ossification by controlling osteoblast polarity and the orientation of cell divisions (Galea et al., 2015).

We recently found an essential role for the E3 ligase “Neuronal precursor cell-expressed developmentally downregulated 4” (NEDD4) in intramembranous ossification and craniofacial development (Wiszniak et al., 2016, Wiszniak et al., 2013b). Mice lacking *Nedd4* specifically in neural crest cells or Osx-positive osteoblast precursors have profound reduction in craniofacial bone that arises from reduced osteoblast proliferation. However, how NEDD4 regulates osteoblast development remained unknown.

Here we have found that NEDD4 ubiquitinates DVL2 and DVL3 in neural crest cells to regulate the canonical and non-canonical Wnt signalling pathways. In contrast to a role in regulating protein turnover, our data suggest that NEDD4 ubiquitination of DVL primarily acts to reduce activity. Altered Wnt signalling in the absence of NEDD4 leads to increased endochondral-like bone differentiation *in vitro* and a block in intramembranous osteoblast proliferation and maturation *in vivo*. In addition to a major role for NEDD4 and Wnt signalling in promoting proliferation, our data also uncover a novel role for this pathway in regulating mesenchymal cell polarity and osteoblast progenitor maintenance during intramembranous ossification.

## Results

### NEDD4 ubiquitinates DVL proteins in neural crest cells

Using a quantitative mass spectrometry approach we recently uncovered 276 putative NEDD4 targets in neural crest cells (Lohraseb et al., 2022). Given profound cranial bone deficiency in *Nedd4^-/-^* and conditional *Nedd4*-mutant embryos, we explored this dataset for proteins with established roles in bone development. Three ubiquitinated proteins satisfying our stringent criteria to be classified as putative targets were identified in this list, including peptides from Integrin Subunit Alpha V (Itgav), Solute Carrier Family 26 member 2 (Slc26a2), and a peptide that is conserved among DVL 1, 2, and 3. While ITGAV is expressed in osteoblasts and is required for proliferation and bone deposition (Siebers et al., 2005), SLC26a2 primarily regulates chondrocyte proteoglycan sulfation with mutations in humans leading to achondrodysplasia and ossification defects (Forlino et al., 2006). DVL proteins, on the other hand, act as critical mediators of Wnt signalling which controls many stages of osteoblast differentiation (Huybrechts et al., 2020). The overlap in phenotypes between *Nedd4*-deficient embryos and embryos in which Wnt signalling is perturbed (Rodda and McMahon, 2006, Xu et al., 2018a) prompted us to explore DVL1, 2 and 3 as potential NEDD4 targets in neural crest cells. As prior work has suggested that NEDD4 can ubiquitinate DVL1 and DVL2 in epithelial cells and intestinal stem cells (Nethe et al., 2012, Novellasdemunt et al., 2020) we initially confirmed that NEDD4 can ubiquitinate DVL proteins using a cell-based ubiquitination assay in the presence of NEDD4 or a catalytically dead version of NEDD4 (NEDD4-CS) that is unable to transfer ubiquitin to its target proteins (Harvey et al., 2002). Immunoprecipitation of DVL1, 2 and 3 with Myc antibodies was performed on protein lysates from HEK 293-T cells co-transfected with Flag-tagged NEDD4 (or Flag-tagged NEDD4-CS), HA-tagged ubiquitin and Myc-tagged DVL proteins. Blotting for HA to detect ubiquitinated products (Fig. 1A-C) identified enriched ubiquitination of DVL2 and DVL3 in the presence of NEDD4 compared to NEDD4-CS. In both cases a polyubiquitin smear could be seen above 100kDa (Fig. 1B-C). Immunoprecipitation of DVL proteins or NEDD4 from protein lysates of HEK 293-T cells co-transfected with Myc-tagged DVL and Flag-tagged NEDD4 confirmed interactions between all DVL proteins and NEDD4 (Supplemental Fig. 1a-d). Interaction with DVL3 was also validated using immunoprecipitation of native proteins from a neural crest cell line (NC-10-UK) in comparison to CRISPR engineered NC-10-UK cells lacking *Nedd4* (*Nedd4^-/-^*) (Supplemental Fig. 1e). To confirm NEDD4 regulates ubiquitination of DVL2 and DVL3 we next used Tandem Ubiquitin Binding Entities (TUBEs) to enrich ubiquitinated proteins from wild type and *Nedd4^-/-^* neural crest cells. Immunostaining for DVL2 and DVL3 identified a significant decrease in the number of ubiquitinated products in *Nedd4^-/-^* neural crest cells (Fig. 1d-e) therefore identifying DVL2 and DVL3 as NEDD4 substrates in this cell type.

**Figure 1.**
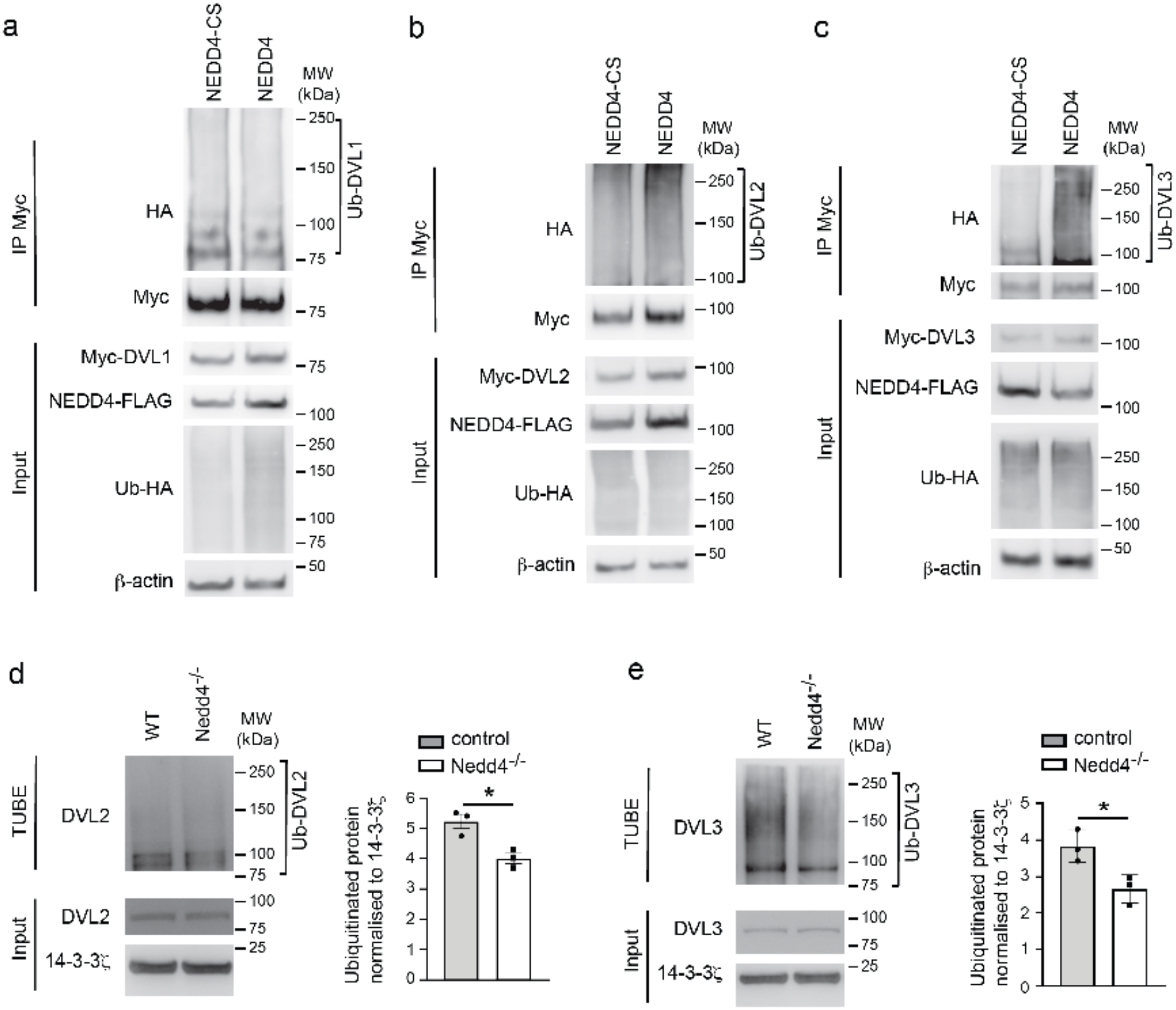
NEDD4 ubiquitinates DVL proteins in neural crest cells. (a-c) *In vivo* ubiquitination assay with HEK 293-T cells transfected with DVL1-Myc (a), DVL2-Myc (b), DVL3-Myc (c), Ub-HA, and Flag-NEDD4 or Flag-NEDD4-CS. Protein lysates were immunoprecipitated with anti-Myc antibodies. Ubiquitinated DVL proteins were identified with anti-HA antibodies. (d-e) *In vivo* ubiquitination assays with WT and *Nedd4^-/-^* neural crest cells. Protein lysates were immunoprecipitated with tandem ubiquitin beads (TUBE) and ubiquitination detected with antibodies recognising DVL2 (d) and DVL3 (e). Quantitation of TUBE assays are shown for WT and *Nedd4^-/-^* neural crest cell lines. * P<0.05.

### NEDD4 regulates Wnt signalling

Ubiquitination of target proteins can inform a variety of functional outcomes including proteasomal degradation, altered localization or activity. To explore if NEDD4 regulates DVL functions we first examined protein stability in neural crest cells. At steady state levels there was no alteration to DVL2 or DVL3 protein abundance in the absence of NEDD4 (Fig. 1d, e), which was confirmed in neural crest cells transfected with *Nedd4* siRNA, NEDD4-FLAG or NEDD4CS-FLAG (Supplemental Fig. 2). As prior studies have suggested that NEDD4 promotes degradation of DVL proteins in other cell types (Nethe et al., 2012, Novellasdemunt et al., 2020) we performed a cyclohexamide chase assay in which protein degradation is measured after inhibiting new protein synthesis. In neural crest cells, DVL3 begins to degrade after 12 hrs of cycloheximide treatment, with degradation reaching around 60% of starting levels after 24 hrs (Fig. 2a). Protein degradation was blocked by inhibiting the proteasome and lysosome with MG132 and chloroquine (Fig. 2a). As protein degradation is indistinguishable in control and *Nedd4^-/-^* neural crest cells after 24 hrs (Fig. 2b) this demonstrates that NEDD4 driven ubiquitination of DVL2 and DVL3 does not promote their proteasomal degradation in this cell type.

**Figure 2.**
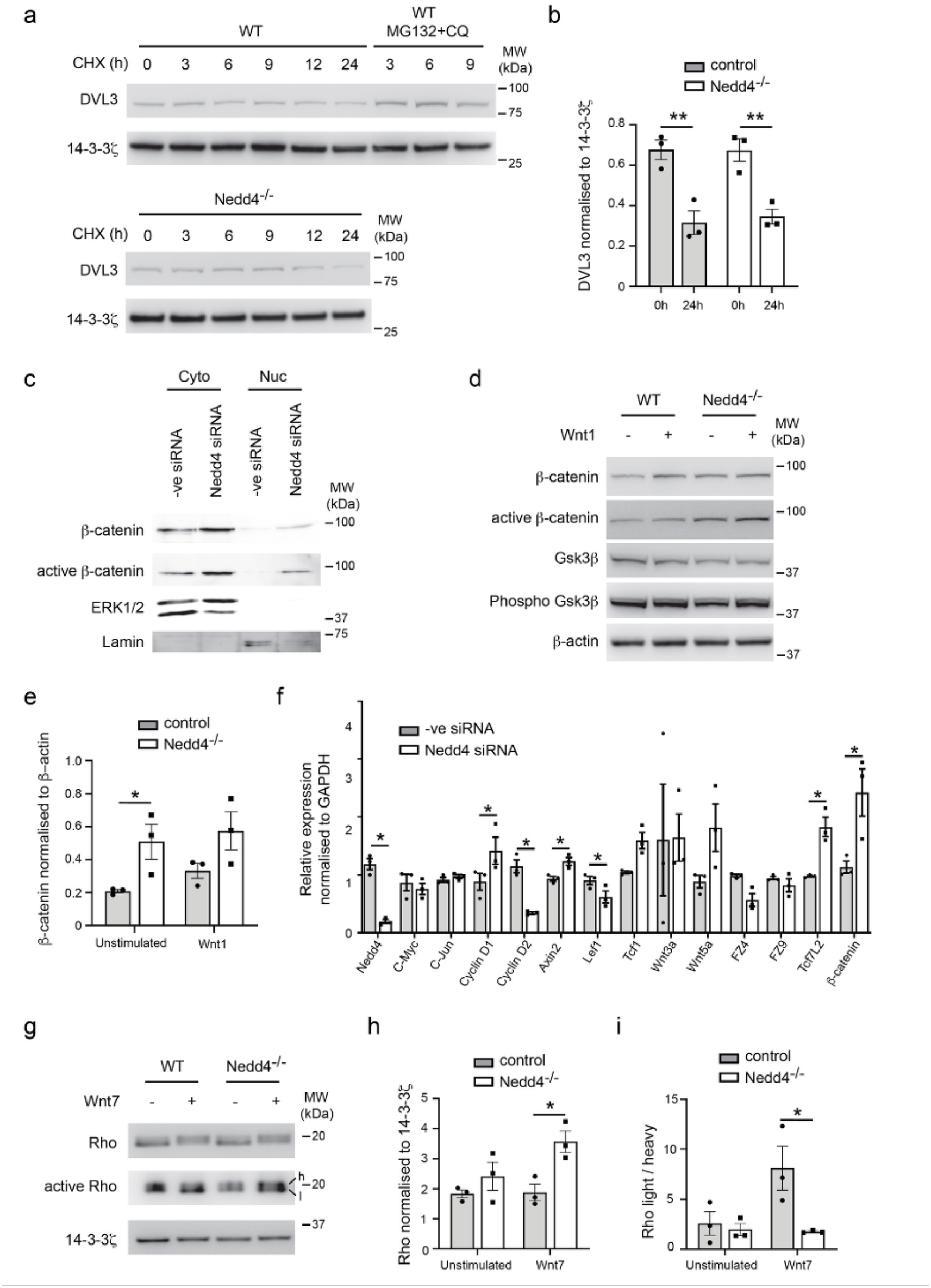
NEDD4 regulates canonical and non-canonical Wnt signalling in neural crest cells. (a) Cycloheximide chase analysis of DVL3 degradation in WT and *Nedd4^-/-^* neural crest cells. (b) Quantitation of cycloheximide chase assay in all WT and *Nedd4^-/-^* neural crest cells. (c) Purification of cytoplasmic and nuclear fractions from neural crest cells treated with control or Nedd4 siRNAs confirmed with antibodies recognising ERK1/2 and Lamin. Antibodies to total and active β-catenin show increased levels in Nedd4-deficient cells. (d) Analysis of canonical Wnt signalling in WT and *Nedd4^-/-^* neural crest cells with and without Wnt1 stimulation. Total and active forms of β-catenin and Gsk3b are identified with specific antibodies. (e) Quantitation of β-catenin levels in WT and *Nedd4^-/-^* neural crest cells with and without Wnt1 stimulation. (f) Quantitative RTPCR of Wnt pathway genes in neural crest cells treated control of Nedd4 siRNAs. (g) Analysis of non-canonical Wnt signalling in WT and *Nedd4^-/-^* neural crest cells with and without Wnt7 stimulation. Total and active forms of Rho are identified with Rho antibodies on total lysate (top, Rho) or after Rhotekin-GST purification (middle, active Rho). Heavy (h) and light (l) molecular weight species of Rho are indicated on the right. (h) Quantitation of total active Rho in WT and *Nedd4^-/-^* neural crest cells with and without Wnt7 stimulation. (i) Quantitation of light / heavy active Rho in WT and *Nedd4^-/-^* neural crest cells with and without Wnt7 stimulation. *, P<0.05; **, P<0.01.

DVL proteins primarily function to relay Wnt signals to the canonical and non-canonical pathways. The effect of NEDD4 deficiency and altered DVL ubiquitination on the Wnt signalling pathway was therefore examined. Knockdown of *Nedd4* in neural crest cells led to an increase in total β-catenin compared to siRNA control, with cell fractionation demonstrating increased β-catenin in the nucleus (Fig. 2c). Activation of the Wnt-DVL pathway leads to relocation of the Axin-Gsk3b complex to the membrane which inhibits serine-threonine phosphorylation and degradation of β-catenin. Using antibodies that specifically recognize unphosphorylated β-catenin we found that the active version of this protein is also increased in neural crest cells treated with *Nedd4* siRNAs (Fig. 2c). We next explored the response of *Nedd4^-/-^* neural crest cells to Wnt activation. Treatment of control neural crest cells with Wnt1 leads to phosphorylation and inactivation of Gsk3 b, with corresponding stabilization of β-catenin (Fig. 2d-e). *Nedd4^-/-^* neural crest cells also respond to Wnt activation in a similar manner, however, total and non-phosphorylated β-catenin levels were increased in both unstimulated and Wnt1 treated cells (Fig. 2d-e). To further explore activation of the canonical pathway in the absence of ligand stimulation we performed qRT-PCR for genes within the Wnt signalling pathway. Consistent with an increase in active β-catenin in the absence of NEDD4 we identified increased expression of Wnt target genes *Axin2*, *cyclinD1* and *TCF-1*, while other target genes such as *C-myc, C-Jun* and *LEF-1* were expressed at similar levels to control (Fig. 2f). In contrast*, cyclinD2* was reduced in *Nedd4*-deficient cells. Unexpectedly, several Wnt pathway genes were also dysregulated in *Nedd4*-deficient cells with increased expression of *β-catenin*, *TCF7l2* and *Wnt5a* (Fig. 2f). Upregulation of Wnt5a, which is primarily a non-canonical Wnt, prompted us to explore activation of small GTPases Rac and Rho that are mediators of the non-canonical pathway. Our initial investigations were unable to detect active Rac in either control of *Nedd4^-/-^* neural crest cells (not shown). Immunostaining for total Rho identified two molecular species of approximately 20-21 kDa that increased in size upon treatment with Wnt7 in both control and *Nedd4^-/-^* neural crest cells (Fig. 2g). Pull down of active Rho with Rhotekin-GST beads identified a significant increase of active Rho (Rho-GTP) in *Nedd4^-/-^* neural crest cells compared to controls after stimulation with Wnt7 (Fig. 2g). Notably, the ratio of small to large active RhoA species was increased in control neural crest cells treated with Wnt7 which was not conserved in *Nedd4^-/-^* cells (Fig. 2h-i). Our data therefore demonstrate a critical role for NEDD4 in regulating Wnt signalling in neural crest cells.

### NEDD4 regulates osteoblast differentiation *in vitro*

Wnt / β-catenin signalling has essential roles in directing osteoblast commitment while simultaneously suppressing adipogenesis (Bennett et al., 2005, Kang et al., 2007). Following osteoblast commitment β-catenin accelerates osteogenesis during endochondral ossification but inhibits maturation during intramembranous ossification (Xu et al., 2018a). To explore if NEDD4 deficiency alters the capacity of precursor cells to form bone matrix we performed an osteogenesis assay with the preosteoblast cell line MC3T3-E1. As this cell line is responsive to hedgehog signalling and to mesodermal transcriptional programs (Pimanda et al., 2006) it provides a useful model to interrogate processes regulating endochondral ossification. Knock down of *Nedd4* in MC3T3-E1 cells led to enhanced osteogenesis compared to control siRNA, as measured by *Col1a1*and *alkaline phosphatase* (*ALP*) expression after 7 days in differentiation media, and by *Osteocalcin*, *Osteopontin* and *Osterix* (Osx) expression, and Alizarin red staining after 18 days in differentiation media (Fig. 3a-b). We next used an alternative cell source to verify the necessity of NEDD4 in ossification. Mouse embryonic fibroblasts (MEFs) have also been used to study mesoderm-like cell differentiation (Saeed et al., 2012). Consistent with previous studies, we found that MEFs lacking NEDD4 preferentially formed osteocytes rather than adipocytes when treated with differentiation media (Fig. 3c-d). This identifies an important role for NEDD4 in regulating osteogenesis.

**Figure 3.**
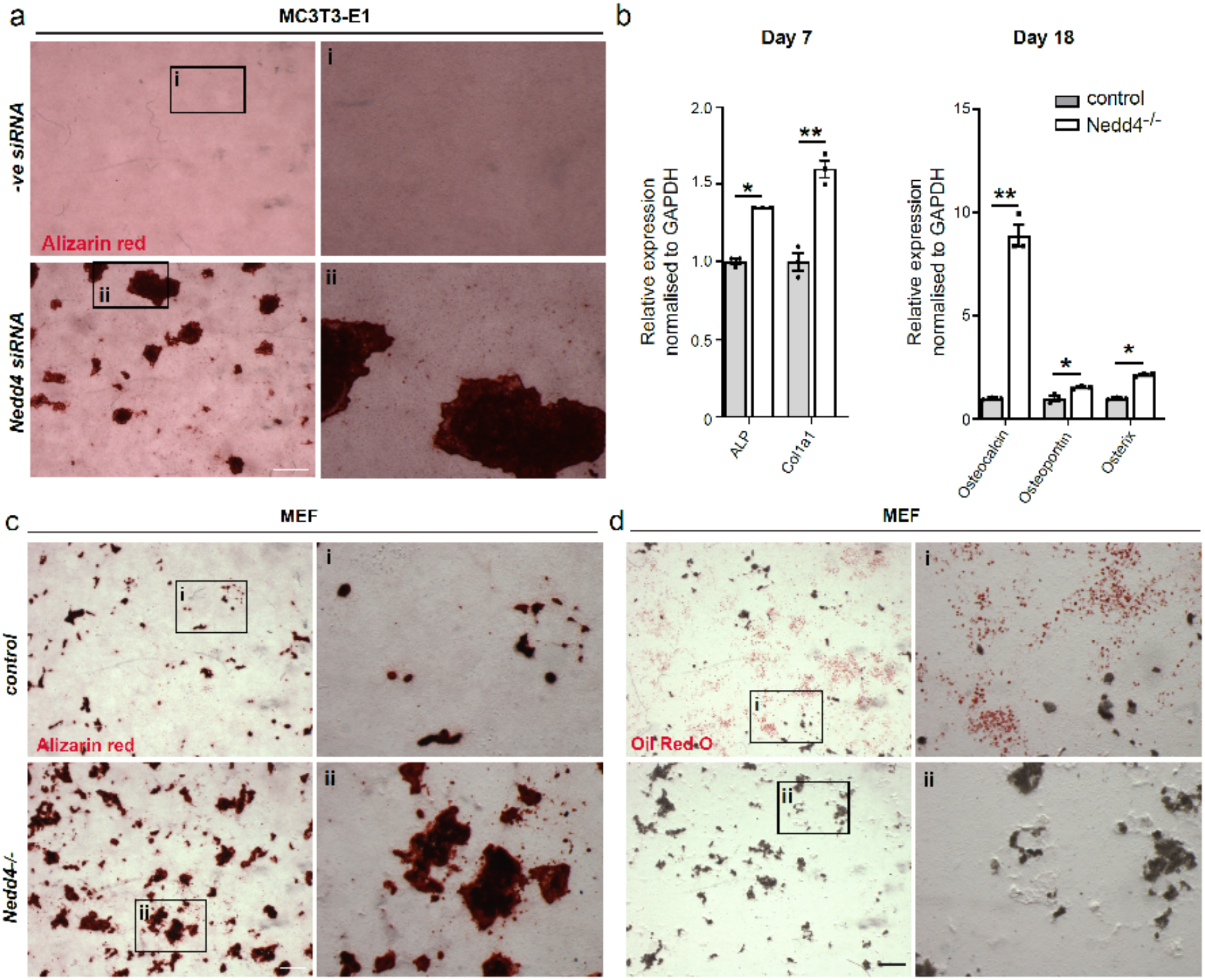
NEDD4 regulates osteoblast maturation *in vitro*. (a) Osteoblast differentiation assay with MC3T3-E1 cells treated with control or Nedd4 siRNAs. Deposition of bone matrix was investigated with Alizarin red staining after 18 days of differentiation. (b-c) Quantitative RTPCR of osteoblast differentiation markers from MC3T3-E1 cells treated with control or Nedd4 siRNAs after 7 (b) or 18 days (c) of differentiation. (c-d) Osteoblast differentiation assay with control and *Nedd4^-/-^* MEFs. Deposition of bone matrix was investigated with Alizarin red staining (c) and formation of adipocytes assayed with Oli Red O (d) after 18 days of differentiation. Scale bars = 50um. *, P<0.05; **, P<0.01.

### NEDD4 regulates Wnt signalling *in vivo*

To explore a role for NEDD4 as a regulator of DVL and Wnt signalling *in vivo* we next examined *Wnt1-Cre; Nedd4^fl/fl^* embryos which lack *Nedd4* in all neural crest cells and their derivatives. DVL proteins form cytoplasmic puncta in response to activation by Wnt signals (Na et al., 2007) and in some circumstances are suggested to translocate to the nucleus to promote transcription of Wnt target genes (Itoh et al., 2005). To identify neural crest derived cells that have transitioned into osteoblast precursors of the frontal and mandible bones we immunostained for RunX2. Consistent with previous analyses, we found a reduction in RunX2 positive cells in each bone precursor of *Wnt1-Cre; Nedd4^fl/fl^* embryos at E12.5 and E13.5 (Fig. 4a and e) (Lohraseb et al., 2022). Within RunX2-positive osteoblast precursors, DVL3 was primarily located in intracellular vesicles rather than being associated with membranes or localized within the nucleus (Fig. 4b). To assess if DVL3 activity is altered in the absence of NEDD4 we quantified the abundance of puncta located over the region of the nuclei in each cell. Notably, we identified a significant increase in DVL3 positive puncta in *Wnt1-Cre; Nedd4^fl/fl^* embryos compared to controls (Fig. 4c), which is consistent with increased activation of DVL3 protein. Moreover, we also identified an increase in total β-catenin and nuclear β-catenin (i.e. PY489) (Rhee et al., 2007) in *Wnt1-Cre; Nedd4^fl/fl^* embryos (Fig. 4d) that results in increased expression of the Wnt target gene Axin2 (Fig. 4e). Immunostaining for RunX2 also suggested that the organisation of osteoblast precursors may be altered in *Wnt1-Cre; Nedd4^fl/fl^* embryos (Fig. 4f). To explore this we quantified polarity of nuclei in osteoblast precursor cells of the frontal bone using the meninges as a reference plane. In contrast to aligning parallel to the meninges in control, we found that the orientation of osteoblast nuclei from *Wnt1-Cre; Nedd4^fl/fl^* embryos was distorted with many cells aligning perpendicular to the meninges (Fig. 4f-g). In addition, we found that the ellipticity of nuclei of *Wnt1-Cre; Nedd4^fl/fl^* embryos was reduced compared to controls, further suggestive of polarization defects (Fig. 4h). Thus, altered regulation of the canonical and non-canonical Wnt pathways in the absence of NEDD4 is conserved *in vivo*.

**Figure 4.**
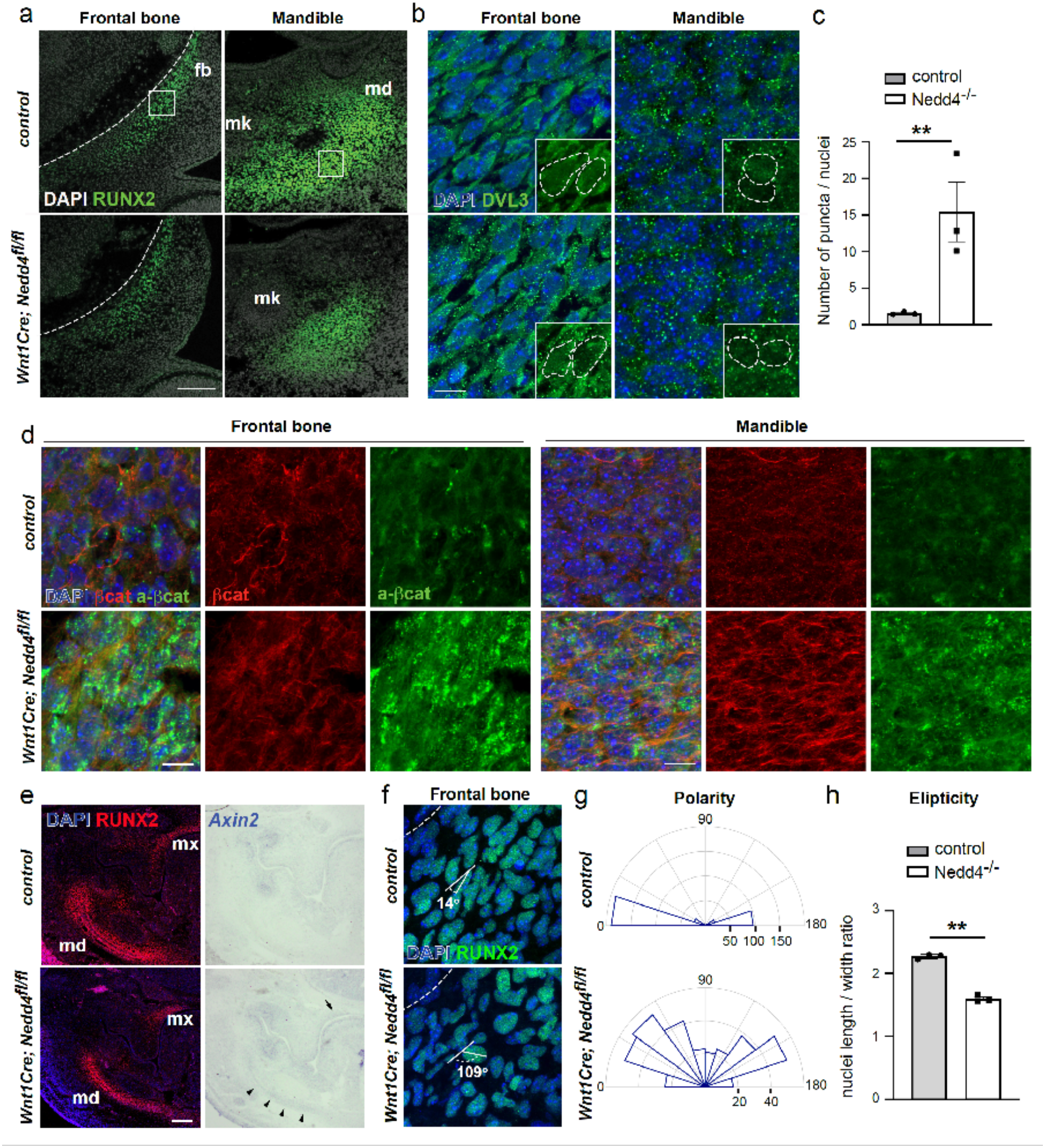
NEDD4 regulates Wnt signalling and osteoblast maturation *in vivo*. (a) Frontal sections of *Wnt1-Cre; Nedd4^fl/fl^* and control E12.5 embryos immunostained for Runx2 to identify osteoblast progenitors. Sections through the frontal bone and mandible are shown at low magnification. Fb, frontal bone; md, mandible; mk, Meckel’s cartilage. Scale bar = 100um. (b) Representative images from the regions boxed in (a) of *Wnt1-Cre; Nedd4^fl/fl^* and control E12.5 embryos immunostained for DVL3. Boxed areas show high magnification images with dashed regions around the nucleus used for quantitation of DVL3. Scale bar = 10um. (c) Quantitation of DVL3 speckles in RunX2 positive cells located in the frontal bone primordia from control and *Wnt1-Cre; Nedd4^fl/fl^* E12.5 embryos. 15 cells were counted from n=3 embryos. Data are presented as mean +/-SEM. *, P<0.05 as determined by type two Student’s t test. (d) Representative images of the frontal bone and mandible from *Wnt1-Cre; Nedd4^fl/fl^* and control E12.5 embryos immunostained for β-catenin and active β-catenin. Scale bar = 10um. (e) Representative images of *Axin2* expression in the mandible from *Wnt1-Cre; Nedd4^fl/fl^* and control E12.5. Scale bar = 100um. (f) Representative images of RunX2 positive cells in the frontal bone of *Wnt1-Cre; Nedd4^fl/fl^* and control E12.5 embryos. Dashed line represents the brain meninges that was used as a reference for measuring polarity of each nuclei. Scale bar = 10um. (g) Representative rose plots of cell polarity in the frontal bone of *Wnt1-Cre; Nedd4^fl/fl^* and control E12.5 embryos. (h) Quantitation of nuclei ellipticity in the frontal bone of *Wnt1-Cre; Nedd4^fl/fl^* and control E12.5 embryos. ** P<0.01.

### NEDD4 constrains Wnt signalling to maintain osteoblast progenitors

In the context of intramembranous ossification canonical Wnt signalling is thought to inhibit osteoblast maturation (Xu et al., 2018a), while non-canonical signalling is proposed to promote bone formation through regulating cell polarity (Galea et al., 2015). While cell polarisation is critical for the alignment of osteoblast division in postnatal models of bone growth, its role in regulating progenitor cell maintenance and asymmetric divisions during bone development has not been examined. Our previous analysis of *Wnt1-Cre; Nedd4^fl/fl^* and *Osx-Cre; Nedd4^fl/fl^* embryos found that there was a significant reduction in cranial bone density with a block in maturation after commitment to Osx positive lineage, similar to that observed in mice that have increased or stabilized β-catenin. To explore the origin of this differentiation block we performed a 24hr EdU chase in combination with Ki67 labelling to quantitate cell proliferation and cell cycle exit as a measure of progenitor cell maintenance (Fig. 5a-b). The proportion of RunX2 positive osteoblasts that were Edu positive was significantly reduced in *Wnt1-Cre; Nedd4^fl/fl^* embryos compared to controls (Fig. 5b-c). In addition, we observed a significant reduction in the proportion of osteoblast progenitors that remained in the cell cycle after incorporating Edu (Fig. 5d). Thus, a block in osteoblast maturation is underpinned by reduced proliferation and reduced progenitor cell maintenance in *Nedd4-deficient* embryos.

**Figure 5.**
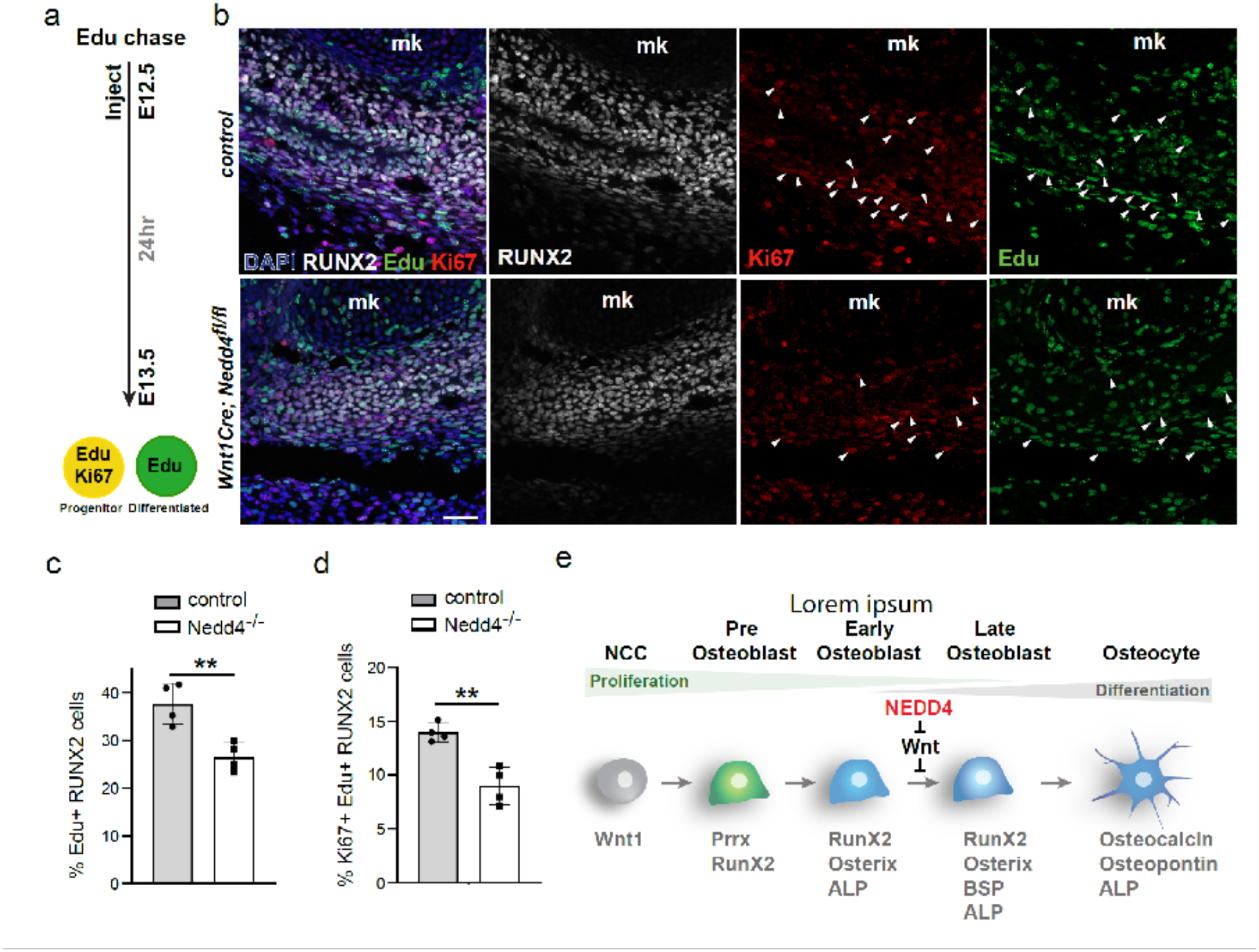
NEDD4 regulates osteoblast proliferation and progenitor cell maintenance. (a) Schematic of the experimental design. (b) Representative images of RunX2 positive cells in the mandible of *Wnt1-Cre; Nedd4^fl/fl^* and control E13.5 embryos stained for Ki67 and EdU. Arrowheads represents double positive EdU and Ki67 cells. Scale bar = 100um. (c) Quantitation of EdU positive osteoblast precursors that have proliferated in the mandible of *Wnt1-Cre; Nedd4^fl/fl^* and control E13.5 embryos. (c) Quantitation of EdU and Ki67 positive osteoblast progenitors that remain proliferated in the mandible of *Wnt1-Cre; Nedd4^fl/fl^* and control E13.5 embryos. ** P<0.01. (e) Schematic showing the role of NEDD4 as a negative regulator of Wnt signalling to promote intramembranous osteoblast maturation.

## Discussion

The work presented here identifies NEDD4 as an important negative regulator of Wnt signalling during intramembranous ossification and provides new insight into the molecular mechanisms underlying craniofacial bone development. We identify DVL2 and DVL3 as NEDD4 substrates in neural crest cells and show that NEDD4-mediated ubiquitination regulates DVL activity independently of protein degradation. In the absence of NEDD4, both canonical and non-canonical Wnt signalling are increased, accompanied by altered osteoblast precursor organisation, reduced progenitor maintenance and impaired osteoblast maturation *in vivo*. Together, these findings identify NEDD4-mediated ubiquitination as a mechanism for constraining Wnt signalling and maintaining the balance between proliferation and differentiation during neural crest-derived osteoblast development.

DVL proteins are central mediators of Wnt signalling, coordinating the transmission of signals through canonical and non-canonical pathways. While previous studies have identified context-dependent roles for NEDD4 in promoting DVL degradation (Nethe et al., 2012, Novellasdemunt et al., 2020), our findings identify a distinct role for NEDD4 in ubiquitinating DVL2 and DVL3 in neural crest cells. Despite detecting interactions between NEDD4 and all three DVL proteins, we only observed enhanced ubiquitination of DVL2 and DVL3. Furthermore, neither their steady-state abundance nor protein stability was altered following NEDD4 deficiency, suggesting that ubiquitination primarily regulates DVL activity rather than promoting degradation. This is consistent with previous findings that NEDD4 predominantly directs lysine-63-linked ubiquitination (Fang et al., 2014, Lohraseb et al., 2022), which can regulate protein interactions, localisation and activity independently of degradation. Such differences in substrate specificity and functional outcomes may reflect cell-specific variation in the expression of adaptor proteins and other components of the ubiquitination machinery (Boase and Kumar, 2014).

Our findings further suggest that NEDD4-mediated ubiquitination constrains both canonical and non-canonical Wnt signalling. In the absence of NEDD4, we observed increased total, active and nuclear β-catenin, together with elevated expression of several Wnt-responsive genes. We also identified increased Rho activation following Wnt stimulation. Although DVL proteins are generally considered to direct signalling through distinct downstream pathways, there are examples in which Wnt ligands activate both canonical and non-canonical signalling simultaneously (Almeida et al., 2005, Nalesso et al., 2011, Qiu et al., 2011). Our findings raise the possibility that NEDD4-mediated ubiquitination of DVL provides a mechanism for restricting both signalling pathways and coordinating the strength and duration of Wnt responses. However, it remains possible that additional NEDD4 substrates contribute to these effects. For example, NEDD4 also targets Profilin 1 (PFN1), which has important functions in cytoskeletal regulation and non-canonical Wnt signalling (Lohraseb et al., 2022). Defining the specific lysine residues and ubiquitin linkage types targeted on DVL2 and DVL3 will therefore be important for establishing the molecular basis of this regulation.

An additional finding was the presence of multiple molecular species of active Rho in neural crest cells and their differential regulation following NEDD4 deficiency. Rho comprises three closely related family members, RhoA, RhoB and RhoC, which share downstream effectors but also have distinct functions (Pronk et al., 2019). RhoA and RhoB are expressed during neural crest development (Groysman et al., 2008) and have established roles in bone formation, with RhoA promoting osteogenic differentiation and RhoB regulating osteoblast proliferation and migration (Diao et al., 2017, Strzelecka-Kiliszek et al., 2017). The 1–2 kDa difference between the molecular species identified in our study is unlikely to arise from ubiquitination alone and may instead reflect different Rho isoforms or other post-translational modifications, including phosphorylation, acetylation and palmitoylation (Phuyal and Farhan, 2019). While their precise identity remains unresolved, the increased abundance of active Rho and altered ratio of molecular species in Nedd4-deficient cells suggest that NEDD4 influences the regulation of Rho signalling downstream of non-canonical Wnt activation.

Our findings also reveal context-dependent roles for NEDD4 in osteoblast development. *In vitro*, NEDD4 deficiency enhanced osteogenic differentiation in MC3T3-E1 cells and promoted osteogenic rather than adipogenic differentiation in mouse embryonic fibroblasts. This is consistent with the established role of canonical Wnt signalling in promoting osteoblast lineage commitment while suppressing alternative mesenchymal cell fates (Bennett et al., 2005, Kang et al., 2007). However, β-catenin has distinct effects on osteoblast differentiation depending on the developmental context, promoting osteogenesis during endochondral ossification while inhibiting osteoblast maturation during intramembranous ossification (Xu et al., 2018a). This provides a potential explanation for the contrasting effects of NEDD4 deficiency observed in our *in vitro* and *in vivo* models, which do not recapitulate the developmental environment of neural crest-derived osteoblasts. Thus, NEDD4 appears to have context-dependent functions in osteogenesis, restraining differentiation in mesoderm-like *in vitro* models while supporting osteoblast progenitor maintenance and maturation during intramembranous ossification.

Consistent with our previous studies demonstrating an essential role for NEDD4 in craniofacial bone formation (Wiszniak et al., 2013b, Wiszniak et al., 2016), neural crest-specific deletion of Nedd4 resulted in reduced osteoblast precursor populations and impaired bone development. Notably, craniofacial cartilage formation appeared relatively unaffected, suggesting that the phenotype does not arise from a switch between osteoblast and chondrocyte differentiation. Previous analyses also identified similar numbers of Osx-positive cells at the earliest stages of osteoblast commitment in Nedd4-deficient embryos, with a progressive reduction in these populations during subsequent development (Wiszniak et al., 2013b, Wiszniak et al., 2016). Together, these observations suggest that NEDD4 is particularly important following osteoblast lineage commitment, where it supports progenitor maintenance and subsequent maturation. This is consistent with mouse models in which stabilisation of β-catenin in Osx-positive cells impairs intramembranous osteoblast maturation (Rodda and McMahon, 2006, Xu et al., 2018a). Similarly, activating GNAS mutations (R201H), which cause fibrous dysplasia, are associated with increased β-catenin signalling and reduced intramembranous osteoblast maturation (Xu et al., 2018a). Thus, excessive canonical Wnt signalling following osteoblast commitment may contribute to the impaired maturation and reduced bone formation observed in Nedd4-deficient animals.

In addition to altered canonical Wnt signalling, our findings suggest that NEDD4 deficiency disrupts osteoblast precursor organisation and polarity. Non-canonical Wnt signalling has established roles in regulating cell polarity during skeletal development, including osteoblast polarisation in the developing frontal bone (Thysen et al., 2016), chondrocyte polarity during embryonic long bone formation (Gavin et al., 1990, Li and Dudley, 2009, Wang et al., 2011, Yamaguchi et al., 1999) and the orientation of osteoblast divisions during postnatal bone formation

(Galea et al., 2015). The altered nuclear orientation and reduced nuclear ellipticity observed in Nedd4-deficient osteoblast precursors are consistent with disrupted cellular organisation and polarisation. As cell polarity is closely linked to the regulation of symmetric and asymmetric cell divisions and progenitor maintenance (Knoblich, 2010), these changes may contribute to the progressive reduction in proliferating osteoblast progenitors observed during development. Indeed, we identified reduced EdU incorporation and a decreased proportion of EdU-positive cells remaining Ki67-positive following the chase period, indicating impaired proliferation and altered cell-cycle progression. While these findings are consistent with a role for NEDD4 and non-canonical Wnt signalling in maintaining osteoblast progenitors through the regulation of cell polarity, we have not directly examined mitotic spindle orientation or asymmetric cell division. Further investigation will therefore be required to establish the precise mechanism linking NEDD4, cell polarity and progenitor maintenance.

An important question arising from these findings is the fate of osteoblast progenitors that exit the cell cycle in the absence of NEDD4. Our previous expression analyses did not identify evidence of premature osteoblast differentiation in Nedd4-deficient embryos (Wiszniak et al., 2013b, Wiszniak et al., 2016), suggesting that these cells may instead enter a quiescent state or become arrested during their differentiation programme. Similar outcomes have been observed in mouse models with stabilised β-catenin in Osx-positive cells, where excessive canonical Wnt signalling impairs osteoblast maturation without necessarily promoting terminal differentiation (Rodda and McMahon, 2006, Xu et al., 2018a). Together, these observations suggest that reduced bone formation following NEDD4 deficiency reflects the combined consequences of excessive β-catenin, altered cell polarity and impaired maintenance of the proliferative osteoblast progenitor population.

Alterations in Wnt signalling underlie several skeletal pathologies, including disorders affecting craniofacial bone development (Huybrechts et al., 2020). Although manipulating Wnt signalling has considerable therapeutic potential, its complexity and the distinct roles of canonical and non-canonical pathways during endochondral and intramembranous ossification present substantial challenges. Our findings identify NEDD4-mediated ubiquitination of DVL2 and DVL3 as a potential mechanism for coordinating both Wnt signalling pathways. A greater understanding of the molecular mechanisms regulating this post-translational modification may therefore provide additional opportunities to modulate Wnt signalling in a context-dependent manner and potentially expand therapeutic approaches for skeletal disorders.

In conclusion, our study identifies NEDD4 as an important negative regulator of DVL activity and Wnt signalling during neural crest-derived osteoblast development. By identifying DVL2 and DVL3 as NEDD4 substrates, we provide a mechanism through which ubiquitination can constrain canonical and non-canonical Wnt signalling independently of substrate degradation. Our findings further suggest that NEDD4-dependent regulation of Wnt signalling is required to maintain osteoblast progenitor populations, regulate cell organisation and support osteoblast maturation during intramembranous ossification. These findings provide new insight into the molecular regulation of craniofacial skeletal development and establish a link between ubiquitination, Wnt signalling and osteoblast progenitor maintenance.

## Methods

### Mouse lines

All experiments were carried out in accordance with ethical guidelines of the SA Pathology and University of South Australia Animal Ethics Committees. To obtain embryos of defined gestational ages, mice were mated in the evening, and the morning of vaginal plug formation was counted as embryonic day (E) 0.5. Pregnant dams were humanely euthanized at relevant days post vaginal plug detection by CO_2_ inhalation and cervical dislocation. To remove *Nedd4* specifically in NCCs we crossed *Wnt1-Cre;Nedd4^fl/+^* males to *Nedd4^fl/fl^* females as previously described(Kawabe et al., 2010, Wiszniak et al., 2016). *Nedd4^-/-^* mice were maintained on mixed Sv129 and CD1 background as previously described (Cao et al., 2008).

### Cell and tissue culture

The immortalized neural crest cell line NCU10K (Wiszniak et al., 2013b) and HEK 293-T were grown in DMEM (Life Technologies) supplemented with 10% fetal calf serum and penicillin–streptomycin at 37 °C with 5% CO2. MC3T3-E1 and primary mouse embryonic fibroblasts (MEF) were grown in a-MEM (Life Technologies) supplemented with 10% fetal calf serum and penicillin–streptomycin at 37 °C with 5% CO2. Plasmid transfections were carried out with Lipofectamine 3000 (Life Technology) according to the manufacturer’s recommendations. siRNA transfections were performed using RNAimax (Life Technology) and Nedd4 Stealth siRNA (Life Technology) or low GC control siRNA (Life Technology) for 48hrs before harvesting. Translation shut-off experiments were performed with 50 μg/ml of cycloheximide in normal growth media. NCCs were seeded in 12-well plates with equal number of cells in each well. Following treatment with cycloheximide for the indicated time points cells were harvested for immunoblotting analysis.

### Immunoprecipitation and western blot

Cells were lysed in NP-40 buffer (137mM NaCl, 10mM Tris pH 7.4, 10% glycerol, 1% NP-40, 2mM sodium fluoride and 2mM sodium vanadate) containing Complete Protease Inhibitors (Roche). For immunoprecipitation, the supernatants were precleared with mouse Ig-coupled Sepharose beads for 30 min at 4°C. The precleared lysates were incubated for 2 hrs at 4°C with 2 ug/ml of anti-Flag (Sigma) or anti-Myc (Cell signalling, 9E10) and control IgG (Sigma) absorbed to protein G-Sepharose (Amersham Biosciences). The sepharose beads were washed 3 times with lysis buffer before being boiled for 5 min in SDS-PAGE sample buffer. Protein samples were separated by SDS-PAGE and transferred to Amersham Hybond-P PVDF membrane (GE Healthcare). Membranes were blocked in 5% skim milk powder in TBS with 0.1% Tween 20. The following primary antibodies were used: anti-Rho (Cell Signalling, 1 in 1000), anti-total β-catenin (Cell Signalling Technologies, 1 in 1000), anti-non-phospho-β-catenin (Cell signalling, 1 in 1000), anti-DVL3 (Cell Signalling -1 in 1000), anti-Gsk3b (Cell Signalling – 1 in 1000), anti-pGsk3b (Cell Signalling – 1 in 1000), anti-ERK1/2 (Cell Signalling – 1 in 1000), anti-Lamin A (Cell Signalling – 1 in 1000), anti-NEDD4 (BD Bioscience, 1 in 3000), anti-ubiquitin P4G7 (Covance, 1:1000), anti 14-3-3zeta(Ramshaw et al., 2013) (1:1000) and mouse IgG isotype control (Jackson, used at 4ug/mg of lysate).

### TUBE Ubiquitination Assay

NCU10K cells were lysed in non-denaturing lysis buffer (20mM sodium phosphate buffer pH 7.5, 150mM NaCl, 5% Glycerol, 1% NP40, Complete protease inhibitor cocktail (Roche), 2.5mM sodium pyrophosphate, 1mM β-glycerophosphate, 1mM sodium orthovanadate). Tandem Ubiquitin Binding Entities (TUBE, Life Sensors) assay was performed as described by manufacturers on protein lysate to pull down ubiquitinated protein. Immunoprecipitated material eluted in 2x SDS load buffer and separated on a 4-12% NuPAGE polyacrylamide gel.

### Rho GTPase activation assay

NCU10K cells were grown in DMEM (Life Technologies) supplemented with 10% fetal calf serum. Prior to treatment cells were serum starved in DMEM / 0.5% FBS overnight prior to treatment with 150 ug/ml of Wnt-7 for 3 hrs. Cells were lysed in NP-40 buffer (137mM NaCl, 10mM Tris pH 7.4, 10% glycerol, 1% NP-40, 2mM sodium fluoride and 2mM sodium vanadate) containing Complete Protease Inhibitors (Roche). Protein lysates were used to perform Rho GTPase purification (Cells Signalling, Kit #9968) according to manufacturers instructions. Immunoprecipitated material eluted in 2x SDS load buffer and separated on a 4-12% NuPAGE polyacrylamide gel. GTP-bound Rho were detected using Rho antibodies provided with the kit.

### Cell fractionation for cytosol / nucleus β-catenin analysis

Cells were washed with PBS and lysed in cytosolic lysis buffer (10 mM HEPES, pH 7.9, 10 mM KCl, 0.1 mM EDTA, 0.4% NP-40, and protease inhibitors) for 15 min on ice. The homogenate was then centrifuged at 3000 × g for 3 min to sediment nuclei, and the pellet was used to make the nuclear fraction(Cox et al., 2004). The supernatant was resedimented at 3000 × g for 5 min, and the resulting supernatant was the cytosolic fraction. The nuclear pellet was washed with cytosolic lysis buffer, resuspended in nuclear lysis buffer (20 mM HEPES, pH 7.9, 0.4 M NaCl, 1 mM EDTA, 10% glycerol, and protease inhibitors), sonicated on ice, and sedimented at 15,000 × g for 5 min, and the resulting supernatant was the nuclear fraction. Nuclear and cytosolic extract volumes were equalized and resolved by SDS–PAGE and blotted with anti-β-catenin antibodies.

### Immunohistochemistry

Cells and tissue sections were fixed in 4% paraformaldehyde. Embryos were embedded in OCT compound and cryosectioned at 12µm. Cryosections and fixed cells were blocked in 10% DAKO serum-free blocking solution in PBST (0.1% Triton X-100). The following primary antibodies and stains were used: anti-RunX2 (Cell Signalling, 1 in 200), anti-total β-catenin (Cell Signalling Technologies, 1 in 500), anti-PY489 β-catenin (DSHB, 1 in 50), anti-DVL3 (Cell Signalling, 1 in 200). The following secondary antibodies were used at 1:200 dilution: anti-rabbit AlexaFluor 488 (Life Technologies #A21206); anti-rabbit AlexaFluor 555 (Life Technologies #A31572); anti-mouse AlexaFluor 647 (Life Technologies #A31571); anti-mouse AlexaFluor 488 (Life Technologies #A21202); anti-rat AlexaFluor 488 (Life Technologies #A21208). Tissue sections and cells were mounted in Prolong Diamond Anti-fade with DAPI (Life Technologies #P36962). Images were acquired using a Zeiss LSM 800 confocal microscope.

### In situ hybridization

Section *in situ* hybridisation was performed as described(Schwarz et al., 2004). Riboprobes were transcribed from plasmids containing cDNA sequences for *Runx2* and *Axin-2.* For each probe, control and mutant embryos were developed for the same amount of time.

### EdU administration and staining

EdU (5-ethynyl-2’-deoxyuridine) (Life technologies) was prepared in PBS at 10 mg/ml and stored at -20C until use. To label proliferating cells EdU was delivered by intraperitoneal injections to pregnant dams at E12.5 at a dose rate of 50 mg/kg of body weight. Embryos were collected from pregnant dams 24 hrs after injection. Cryosections of EdU labeled embryos were incubated with Click-iT EdU Kit Alexa-594 conjugated (Life Technologies) following staining with primary antibodies.

### MCT3T3-E1 osteoblast differentiation assay

MC3T3-E1 cells were differentiated in a-MEM (Life Technologies) supplemented with 10% fetal calf serum, 50ug/ml Ascorbic Acid, and 10mM *β*-*Glycerophosphate*. siRNA transfections were performed using RNAimax (Life Technology) and Nedd4 Stealth siRNA (Life Technology) or low GC control siRNA (Life Technology) at day 0, day 7 and day 14. The cells were washed with PBS, and fixed in 4% PFA for 15 min. After fixation the cells washed with distilled water for 2–3 times. Cells incubated in 40 mM Alizarin red staining solution for 5 min. at the dark. Finally, cells washed by distilled water 4 times to remove the excess staining. The alizarin red staining solution was prepared by diluting the alizarin red staining powder (Sigma-Aldrich) in distilled water.

### MEF osteoblast differentiation assay

Primary MEFs were isolated from *Nedd4^+/+^* and *Nedd4^-/-^* embryos as previously described(A, 2007). Cells were cultured on gelatin coated dishes and differentiated in aMEM (Life Technologies) supplemented with 10% fetal calf serum, 50ug/ml Ascorbic Acid, 10mM *β*-*Glycerophosphate and* 100ng/ml BMP2 (R&D). siRNA transfections were performed using RNAimax (Life Technology) and Nedd4 Stealth siRNA (Life Technology) or low GC control siRNA (Life Technology). The cells were washed with PBS, and fixed in 4% PFA for 15 min. After fixation the cells were washed with distilled water for 2–3 time prior to incubation in 40 mM Alizarin red staining solution for 5 min. For Oil red staining, cells were washed with 60% isopropanol and stained with Oil Red for 15 min (freshly prepared 0.5 g in 100ml isopropanol (Sigma)). Cells were washed with distilled water 4 times to remove the excess staining.

### Imaging

High resolution images for in situ hybridization, Alizarin red and Oil Red were recorded on an SZX10 inverted microscope (Olympus) equipped with an OCRA-ER digital CCD camera (Hamamatsu) and processed with CellR software (Olympus). Immunohistochemistry images were acquired using a Zeiss LSM 800 confocal microscope.

### Quantitative Reverse Transcription-PCR

Total RNA was isolated from cells using <u>Trizol</u> (Invitrogen) and single stranded cDNA was synthesised using the QuantiTect Reverse Transcription kit (Qiagen) following the manufacturer’s instructions. qPCR was performed with SYBR Green reagent (Qiagen) using the Rotor-Gene 6000 real-time PCR system (Corbett Life Science). Reaction parameters were: 15 min at 95 °C, then cycling of 10 s at 95 °C, 20 s at 55 °C and 20 s at 72 °C; for 45 cycles followed by a melt phase. Relative mRNA levels were quantified using the comparative quantitation method in Rotor-Gene 6000 Series Software. Relative mRNAs levels were then normalised to *GAPDH* mRNA levels. Each PCR was performed in technical triplicates, and each experiment was performed in at least three biological replicates. Error bars represent standard error of the mean (SEM) between biological replicates.

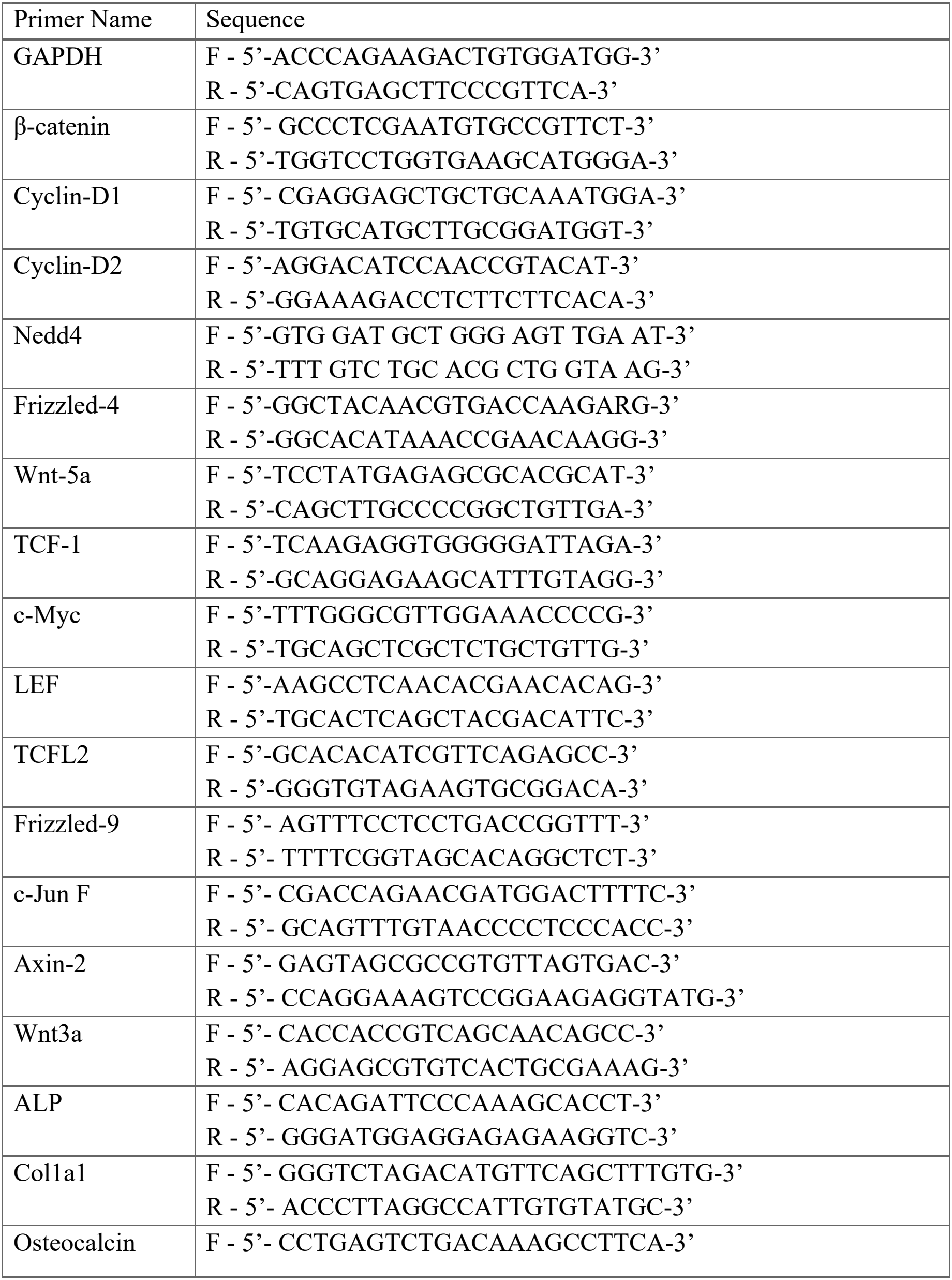
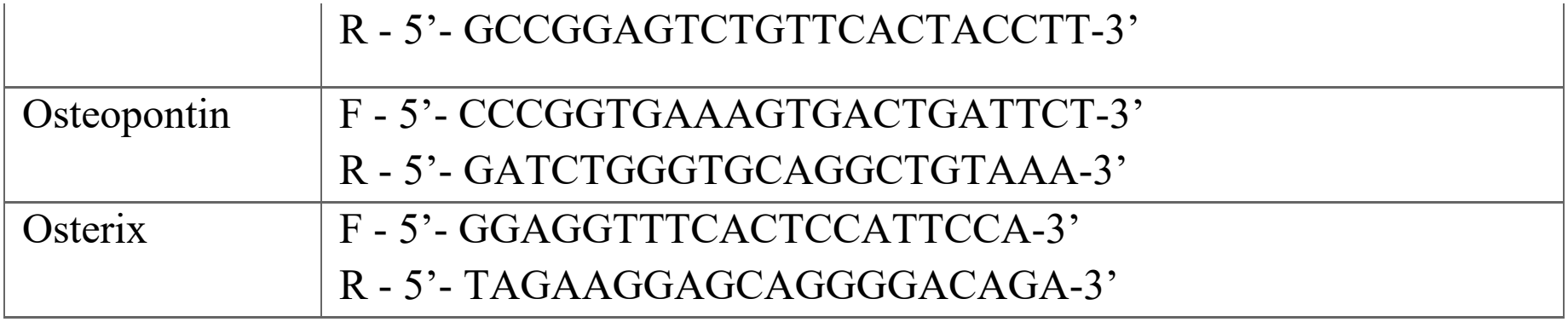

### Quantitation and statistics

Densitometry of all western blot data was performed with ImageJ. Polarisation of RunX2 positive nuclei was measured in comparison to a 0° reference plane that was drawn next to each cell which followed the shape of the meninges. The angle between the reference plane and a line bisecting the longest part of the nuclei was used for generating the rose plots. Nuclear ellipticity was calculated by measuring the length and width of RunX2 positive nuclei and dividing the length by width. All data are presented as mean ± SEM. All studies were analysed using Student’s t test. In all studies, a P value of <0.05 was considered to be statistically significant.

## Acknowledgements

The authors thank Xiangjun Xu for help with genotyping. This work has been supported by the following grants: National Health and Medical Research Council (1144008 and 1144004 to Q.S.) and JSPS KAKENHI Grant Numbers JP25K02269, and by the Takeda Science Foundation (to H.K.).

## Author contributions

I.L., P.M., S.W. and Q.S. conceived the project. I.L, S.W. and Q.S. wrote and edited the manuscript. I.L., S.W., C.M and Q.S. performed all experiments.

## Supplementary Data

**Supplemental Figure 1.**
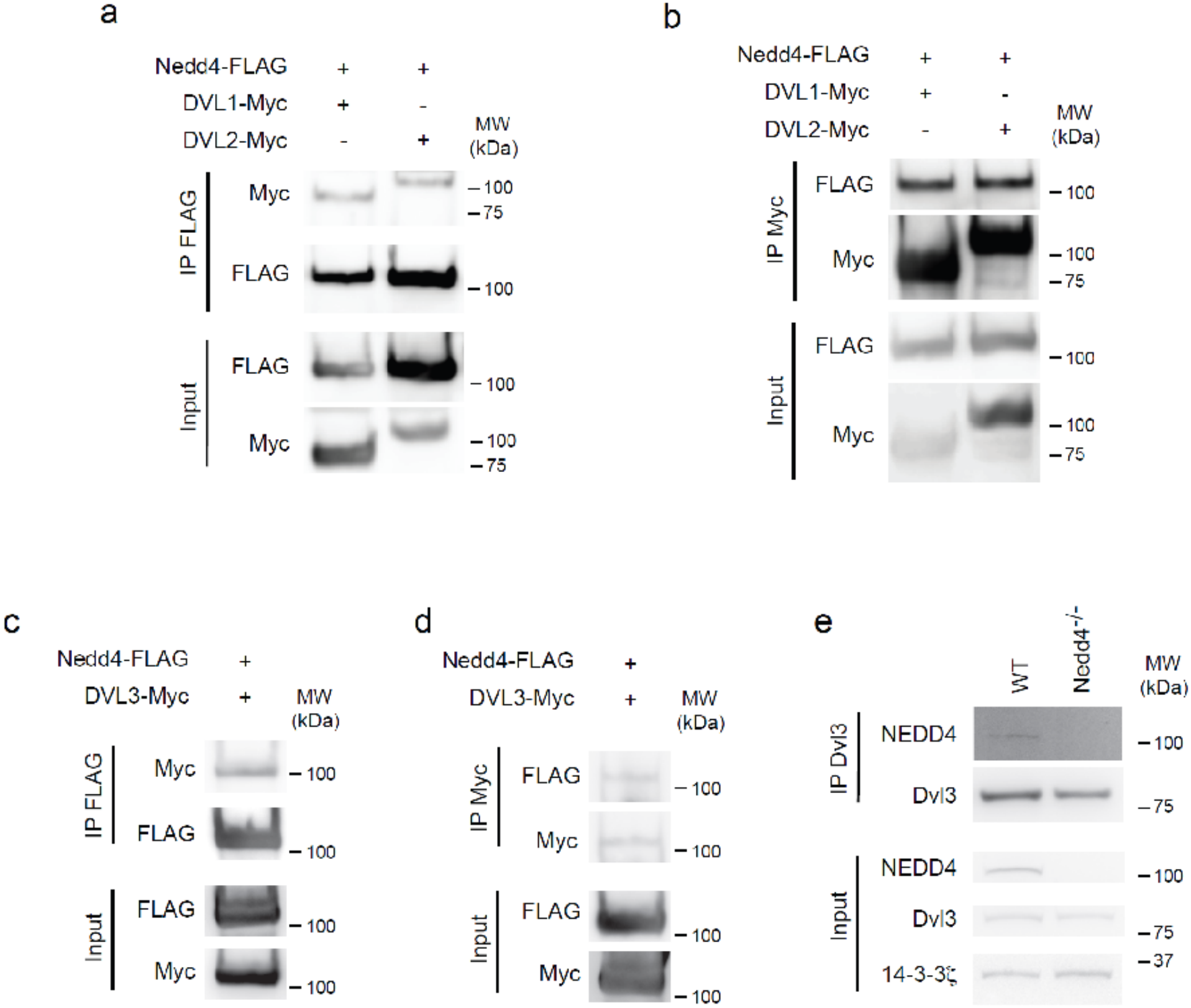
NEDD4 interacts with DVL proteins. (a-b) HEK 293-T cells were transfected with Flag-NEDD4 and DVL1-Myc or DVL2-Myc. DVL proteins were precipitated from protein lysates with Myc antibodies (a) and NEDD4 was precipitated with anti-Flag antibodies (b). Corresponding antibodies were used to recognize co-immunoprecipitated proteins. (c-d) HEK 293-T cells were transfected with Flag-NEDD4 and DVL3-Myc. DVL3 was precipitated from protein lysates with anti-Myc antibodies (c) and NEDD4 was precipitated with anti-Flag antibodies (d). Corresponding antibodies were used to recognize co-immunoprecipitated proteins. (e) DVL3 was precipitated from WT and *Nedd4^-/-^* neural crest cell lysates with anti-DVL3 antibodies. Anti-NEDD4 antibodies were used to recognize co- immunoprecipitated proteins.

**Supplemental Figure 2.**
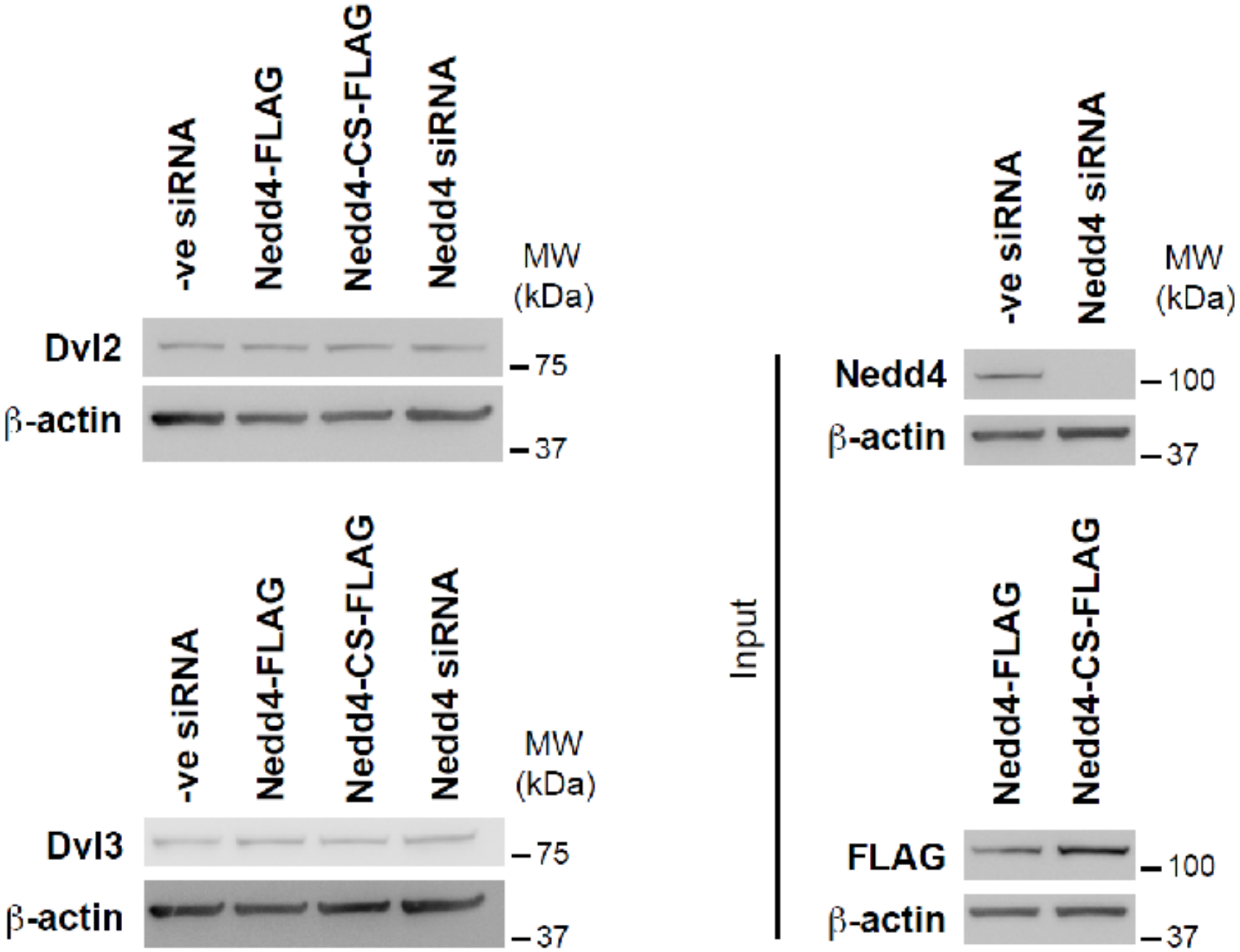
NEDD4 does not regulate DVL turnover. (a) Abundance of DVL2 and DVL3 protein detected with anti-DVL1 and anti-DVL2 antibodies in lysates of WT and *Nedd4^-/-^* neural crest cells, lysates of neural crest cells treated with Nedd4 siRNAs or transfected with Flag-NEDD4 or Flag-NEDD4-CS.

